# Length and Mg^2+^ dependent conformational changes in homopolymeric single-stranded RNA sequences

**DOI:** 10.64898/2026.11.26.769552

**Authors:** Balaka Mondal, Farkhad Maksudov, D. Thirumalai

## Abstract

Despite the important functional roles of single stranded RNA molecules in a number of biological processes, relatively little is known about their conformational ensemble, especially in divalent cations. We use the coarse-grained Three Site Interaction model for RNA (TIS-RNA) to determine the structural changes in rA_30_, rA_120_, and rU_30_ as a function of Mg^2+^ concentration at a fixed monovalent concentration. The Mg^2+^-dependent excess ions around rA_30_ and rU_30_, obtained in simulations, are in good agreement with experiments. Importantly, the agreement between the simulated structure factor and measurements using small angle X-Ray scattering is excellent both in the absence and presence of Mg^2+^. rA_30_ retains local helical order across the Mg^2+^ concentrations studied, including 0 mM, whereas rU_30_ remains disordered. The simulations lead to two predictions. (1) Both rA_30_ and rA_120_ populate two distinct states (one more compact than the other) as Mg^2+^ concentration is increased. At high Mg^2+^ concentrations (30 mM), only the compact state survives in rA_120_, whereas in rA_30_ the extended and compact states coexist. (2) The compact states of both rA_30_ and rA_120_ are hairpin-like and are stabilized by non-neighboring stacking interactions. Such stacks are common in folded RNA structures, and we derived the associated parameters by analyzing more than 2,600 PDB structures. The predictions maybe tested using single-molecule Förster resonance energy transfer (smFRET) experiments. Plausible implications of the results for Mg^2+^-induced phase separation are briefly outlined.

## Introduction

The flexibility of single stranded RNA (ssRNA) molecules enables them to engage in a number of biologically important functions, such as gene expression.^1^ Tracts of homopolymeric adenosine (polyA) at the 3^*′*^ end enhances translation^2^ efficiency and imparts stability to mRNA. Similarly, tracts of uracil (polyU) at the 3^*′*^ end regulate gene expression and serve as tags for the degradation of mRNA. These are a couple of examples of the 170 RNA modifications that control important cellular processes.^3^ The diversity of conformations adopted by ssRNA is much like intrinsically disordered proteins (IDPs). However, unlike most IDPs, electrostatic interactions could substantially modulate the conformations of nucleic acids.^4–6^ Importantly, the many-body base stacking interactions play a key role in determining the conformations of homopolymeric ssRNA. We expect that the interplay between charge effects, mediated by divalent cations, and stacking could in certain sequences induce chain compaction. Such interactions, at the monomer level, could have implications for phase separation into dense and dilute phases.

Besides the relevance in biology, a pioneering study in 1967 established that polyA, without proteins, could undergo phase separation. ^7,8^ More recently, a number of studies have characterized phase separation in homopolymeric^9^ and mixed RNA sequences.^10–12^ Typically, phase transitions in nucleic acids require multivalent cations such as Mg^2+^ or polyamines.^6,13,14^ Molecular simulations, that are sometimes used in conjunction with experiments, have been used to probe the conformational changes in RNA in monovalent cations.^15–21^ In contrast, with the exceptions of a few studies using coarse-grained (CG) models,^22–24^ the interactions of cations, such as Mg^2+^ and Ca^2+^, with nucleic acids have not been investigated, despite their importance. As a prelude to undertaking an in-depth study of Mg^2+^-induced phase separation in ssRNA to complement the experiments,^9^ here we characterize the conformational changes in polyA and polyU as a function of Mg^2+^ at a fixed monovalent salt concentration. To this end, we performed simulations using the Three Site Interaction of model for RNA (TIS-RNA) to assess the impact of Mg^2+^ on ssRNA. Simulations using the TIS-RNA model capture the ion atmosphere around rA_30_ and rU_30_ found in experiments^25^ fairly accurately. Furthermore, the agreement between the calculated and measured Small Angle X-ray Scattering (SAXS) profiles is excellent. The simulations also lead to testable predictions. (1) We show that rA_30_ is helical at all Mg^2+^ concentrations whereas rU_30_ is disordered. (2) As the Mg^2+^ concentration increases, rU_30_ becomes more compact but remains disordered. In contrast, the free energy surface of rA_30_ develops two basins of attraction, populated by an extended and a compact state. At Mg^2+^ concentrations at which poly(rA) phase separates,^9^ the two states have similar free energies. The compact state is stabilized by stacking between bases that are distant along the sequence. (3) The conformations of rA_120_ differ markedly from those of rA_30_. A compact state appears in rA_120_ already at 1 mM Mg^2+^, where it coexists with an extended state. At 30 mM Mg^2+^, rA_120_ undergoes a “folding” transition to compact, hairpin-like structures. Taken together, our results show that the conformations of homopolymeric ssRNA are determined by the interplay between Mg^2+^-mediated charge screening and base stacking, which depends on both the sequence and the length of the chain.

## Methods

### TIS-RNA model with explicit ions

We used the three-interaction-site (TIS) model for RNA, in which each nucleotide is represented by phosphate (P), sugar (S), and base (B) interaction sites.^15,16,22^ The effective potential energy is,

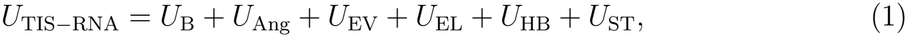

where *U*_B_ and *U*_Ang_ account for chain connectivity and local backbone geometry, *U*_EV_ prevents overlap between interaction sites, *U*_EL_ accounts for electrostatic interactions, *U*_HB_ describes the canonical base pairing, and *U*_ST_ captures the base-stacking interactions. The equilibrium bond lengths and angles were obtained from the TIS representation of an ideal A-form RNA helix.

The bond and angular potentials are,

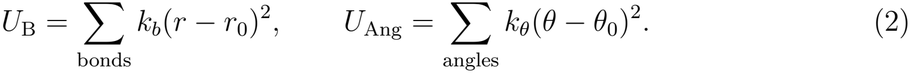

The excluded-volume interaction between sites *i* and *j*, separated by *r*_*ij*_, is

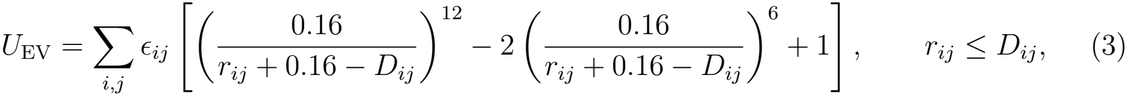

where *D*_*ij*_ = *R*_*i*_ + *R*_*j*_ and 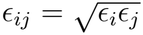. For two RNA interaction sites, *D*_*ij*_ = 0.32 nm, as in the original TIS model.^16^

Electrostatic interactions involving Na^+^, phosphate, and Mg^2+^ are treated explicitly. Thus, the effects of ion screening, ion competition, and ion condensation emerge from the distribution of mobile ions around RNA rather than from an imposed screened interaction.

The electrostatic energy is

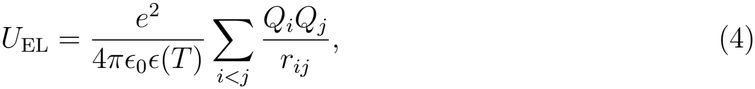

where *Q*_*i*_ is the charge of site *i, ϵ*_0_ is the vacuum permittivity, and *ϵ*(*T*) is the temperature-dependent dielectric constant of water,

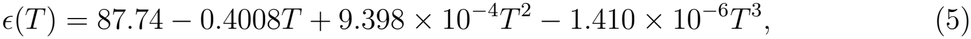

with *T* in degrees Celsius. ^26^ The phosphate bead carries charge *Q*_P_ = −*e*, whereas the explicit cations carry *Q*_Na_ = +*e* and *Q*_Mg_ = +2*e*. Alternatively, one could have treated monovalent ions implicitly using the Debye-Hückel screened Coulomb potential,^27^ as was done recently in investigating ssRNA sequences.^28^ Because we wanted to investigate the competition between monovalent and divalent cations, we treated both on equal footing.

Canonical Watson–Crick base pairing is described using,

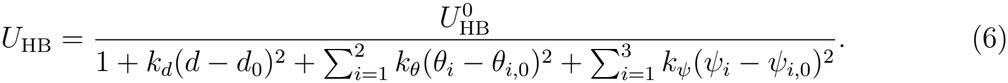

The parameters and construction of *U*_HB_ are given elsewhere.^4^ Because the sequences studied here are homopolymers, canonical Watson–Crick base pairs do not form. Nevertheless, *U*_HB_ is retained in the general force field.

### Neighboring stacking interactions

In the original TIS model,^16,22^ base stacking is restricted to only adjacent nucleotides. However, it is likely that as the length of the nucleic acid increases or if there is phase separation in multi chains^6^ non-neighboring base stacking could be important. Therefore, we write,

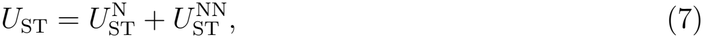

where 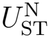 is the nearest-neighbor stacking contribution and 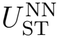 is the non-neighboring stacking interaction. The nearest-neighbor term has the form,

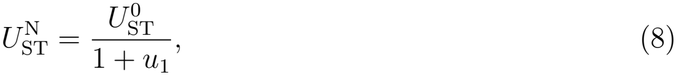

With

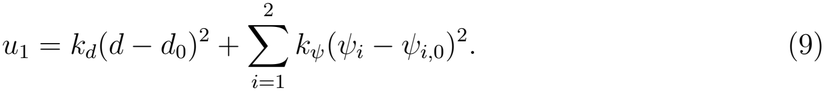

Here, *d* is the distance between adjacent base beads, and the dihedral angles *ψ*_*i*_ specify the local backbone geometry. The reference values are taken from the ideal A-form RNA.

Although nearest-neighbor stacking is essential for describing local order in single-stranded RNA, it cannot account for contacts between bases that are distant along the backbone. Such non-neighboring contacts are common in folded RNA structures and are particularly relevant for poly(rA), which has a strong propensity to form extended stacks and compact tertiary-like arrangements. Hence the need for 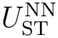 for bases of the same chemical type separated by more than one nucleotide along the sequence.

### Non-neighboring stacking interaction

The non-neighboring stacking 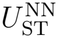 potential was calibrated using stacks identified in approximately 2,649 RNA structures in the Protein Data Bank.^29,30^ Two bases were classified as forming non-neighboring stacks if the backbone separation satisfies |*i* − *j*| *>* 1. In addition, the ring-centroid separation should be at most 0.55 nm and the angle between their base-plane normals is at most 30^*°*^. These criteria identify coplanar or nearly coplanar base arrangements.

For a pair of non-neighboring bases *i* and *j*, the stacking interaction is,

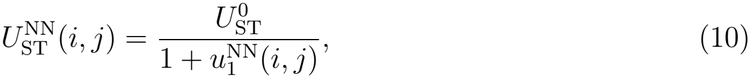

where

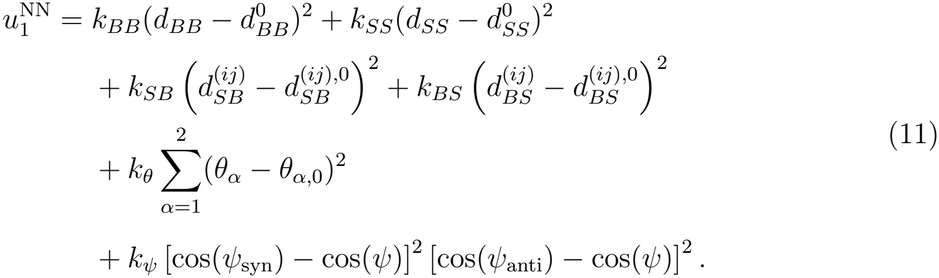

It should be emphasized that the strength 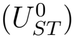 of the non-neighboring and neighboring interactions are identical. The dependence the base enters through the denominators in Eq. 8 and Eq. 10, which is determined by the geometry of the conformation.

The first four terms in the equation above restrain the relative displacement of the two nucleotides. Specifically, *d*_*BB*_ and *d*_*SS*_ are the base–base and sugar–sugar distances and 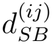 and 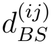 are the distances between the sugar of one nucleotide and the base of the other.

The two angular terms are,

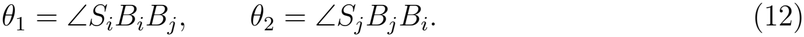

Together, these distances and angle terms specify the relative placement and orientation of the stacked base beads.The dihedral angle

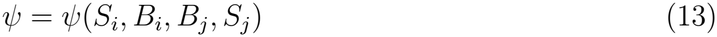

distinguishes the relative glycosidic orientations of the two bases. The PDB analysis shows that non-neighboring stacks populate both syn-like and anti-like orientations. Consequently, the dihedral contribution in Eq. 11 is represented using a double-well potential, with minima at *ψ*_syn_ and *ψ*_anti_. This construction allows both experimentally observed glycosidic orientations.

The equilibrium geometric parameters in Eq. 11 were obtained from the coarse-grained representation of the PDB-derived stacking ensemble. For each parameter, the value at the dominant peak of the corresponding distribution was used as the reference geometry. Using modal, rather than mean values, is important because the stack distributions are asymmetric and structurally heterogeneous. The procedure stabilizes the most probable stacking arrangement while allowing thermal fluctuations around it. The energy scale 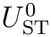 was retained from the previous nearest-neighbor stacking interaction, ^22^ except for A–A stacks. With the original A–A parameters, ⟨cos *θ*_*ij*_⟩ of rA_30_ decays without the oscillations expected for A-form-like single-stranded helices. We therefore parametrized the A–A stacking strength (see SI) to reproduce the helical order (Figure 4B). The 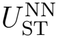(*i, j*) term changes the accessible stacking topology without introducing an independent energy scale. The parameters used to define the non-neighboring stacking interactions are given in Tables S1 and S2.

### Simulations

We used OpenMM,^31^ a high-performance toolkit for molecular simulations, to simulate ssRNA chains in Mg^2+^ solutions, on a Graphics Processing Unit (GPU). We used the Particle-Mesh-Ewald (PME) algorithm,^32^ as implemented in OpenMM to account for the long-range Coulomb interactions. To enhance conformational sampling, the simulations were performed by integrating the Langevin equation in the low friction limit. ^33^ The equation of motion for a coarse-grained bead with coordinate 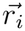, is,

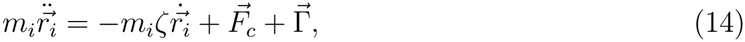

where *m*_*i*_ is the mass of the bead, *ζ* is the friction coefficient, 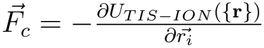, and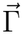 is the random force with a white noise spectrum. The discretized autocorrelation of a Cartesian component of the random force on bead *i* is ⟨Γ(*t*)Γ(*t* + *nh*)⟩ = (2*ζm*_*i*_*k*_B_*T/h*) *δ*_0,*n*_, where *h* is the integration time step, *n* = 0, 1, … is the lag in time steps, and *δ*_0,*n*_ is the Kronecker delta. We integrated the equations of motion using the Langevin leapfrog method ^34^ as implemented in OpenMM, with *h* = 5 fs and *ζ* = 0.01 ps^*−*1^. We simulated homopolymeric rA_30_ and rU_30_ across a range of Mg^2+^ concentrations from 0 to 30 mM, in the presence of 20 mM NaCl at *T* =298 K. We also simulated rA_120_ at 0, 1, and 30 mM Mg^2+^ in 20 mM NaCl at *T* = 298 K. At 0 and 30 mM Mg^2+^, we simulated rA_120_ both with and without the non-neighboring stacking term 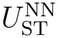.

## Results and Discussion

### Non-neighboring A–A stacks are more prevalent than U–U stacks

To assess the importance of non-neighboring stacking in determining the ensemble of conformations, we first analyzed 2,649 RNA structures in the PDB database^29,30^ and counted the number of A–A and U–U stacks between nucleotides with |*i* − *j*| *>* 1. The criteria for determining non-neighboring stacks from all-atom structures and incorporating them into the TIS-RNA model^22^ are described in Methods (see Figures 1A, C). Both types of NN stacks (A-A and U-U) occur in folded RNAs (Figures. 1C and D). However, the number of A–A stacks (15,705) is far greater than U–U stacks (1,310). We quantify this observation using the relative frequency,

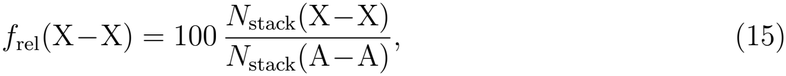

where *N*_stack_(X−X) is the number of non-neighboring stacks between bases of type X. We find that U–U stacks occur at only ≈ 8% of the frequency of A–A stacks (Fig. 1E). Thus, adenines have a marked propensity to form non-neighboring stacks compared to uracil. Thermodynamic models used to predict RNA stability are often based on the nearest-neighbor approximation in which the stability of a fold is computed primarily from stacking between adjacent base pairs.^35,36^ Apart from coaxial stacking of helices, ^37^ stacking between bases that are distant in sequence is not explicitly included in these models. Our analysis shows that formation of such stacks is common in folded RNAs, suggesting that they could also play a role in the conformations of ssRNA. To account for these interactions, we incorporated a non-neighboring stacking potential, 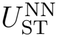, in the TIS-RNA model (see Eqs. 10 and 11 and Methods for details).

**Figure 1:**
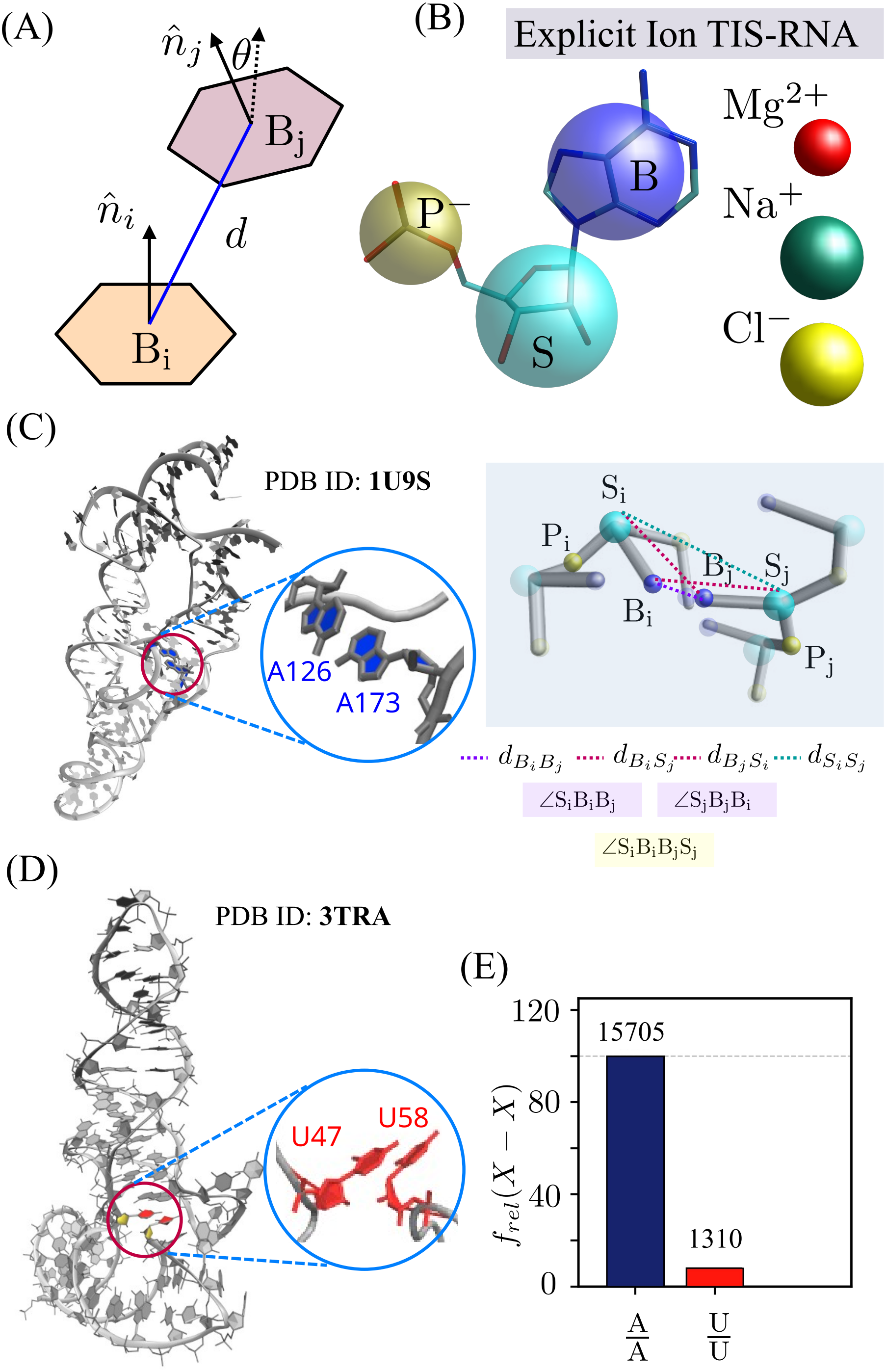
Statistics of non-neighboring stacks. (A) Two non-adjacent bases *i* and *j* (|*i* − *j*| *>* 1) are stacked if the centroid–centroid distance satisfies *d* = |**c**_*i*_ − **c**_*j*_| ≤ 0.55 nm and the angle between the base-plane normals are in the range min(*θ*, 180^*°*^ −*θ*) ≤ 30^*°*^, where 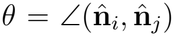. (B) In TIS-RNA model, each nucleotide is represented by phosphate (P, in tan), sugar (S, in cyan) and base (B, in blue) beads located at the geometric centers of the respective atom groups. Ions Mg^2+^, Na^+^, and Cl^*−*^ are modeled explicitly. (C) Representative non-neighboring A–A stack in ribonuclease P (PDB 1U9S), between bases A126 (*i*) and A173 (*j*) in the all-atom representation. Corresponding coarse-grained representation with the distances, angles, and dihedral used in the potential (see Eq. 11). (D) Representative non-neighboring U–U stack in the transfer-RNA (PDB 3TRA), between bases U47 and U58. (E) Relative stacking frequency, *f*_rel_(*X*−*X*) (see Eq. 15), between A-A and U-U bases. The numbers represent A-A and U-U non-neighboring stacks in 2649 PDB structures.

### Ions around rA_30_ **and** rU_30_

To establish that the TIS-RNA model, with non-neighboring stacking potential, captures the ionic environment of ssRNA, we calculated the excess number of cations, Γ_*i*_, around ssRNA. Γ_*i*_ (see Eqs. S6 and S7 in SI) is measured in ion counting experiments. Physically, it is the number of additional ions that are attracted to the RNA, relative to the number that would occupy the same volume in the bulk solution. Figure 2 compares the simulated and experimental^25^ Γ_*i*_ around rA_30_ and rU_30_ as a function of [Mg^2+^], at [NaCl] = 20 mM. For rA_30_, the agreement between simulations and experiments^25^ is good (Figure 2A). The calculated 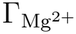 increases from ≈ 0 to ≈ 11 over the range of [Mg^2+^] examined, which closely mimics the experimentally measured values. As a result, at 3 mM Mg^2+^, ≈ 70 % of the RNA charge is neutralized by Mg^2+^. The value of 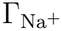 decreases from ≈ 20 to ≈ 5, which is also in accord with experiments. The replacement of Na^+^ by Mg^2+^ is a manifestation of the entropically favored counterion release mechanism. ^38–40^ A single divalent cation neutralizes two phosphate charges, thus releasing two monovalent ions into the bulk.^41^ For rU_30_, the simulations reproduce similar trends (Figure 2B). However, the deviations from experiments are larger compared to rA_30_.

**Figure 2:**
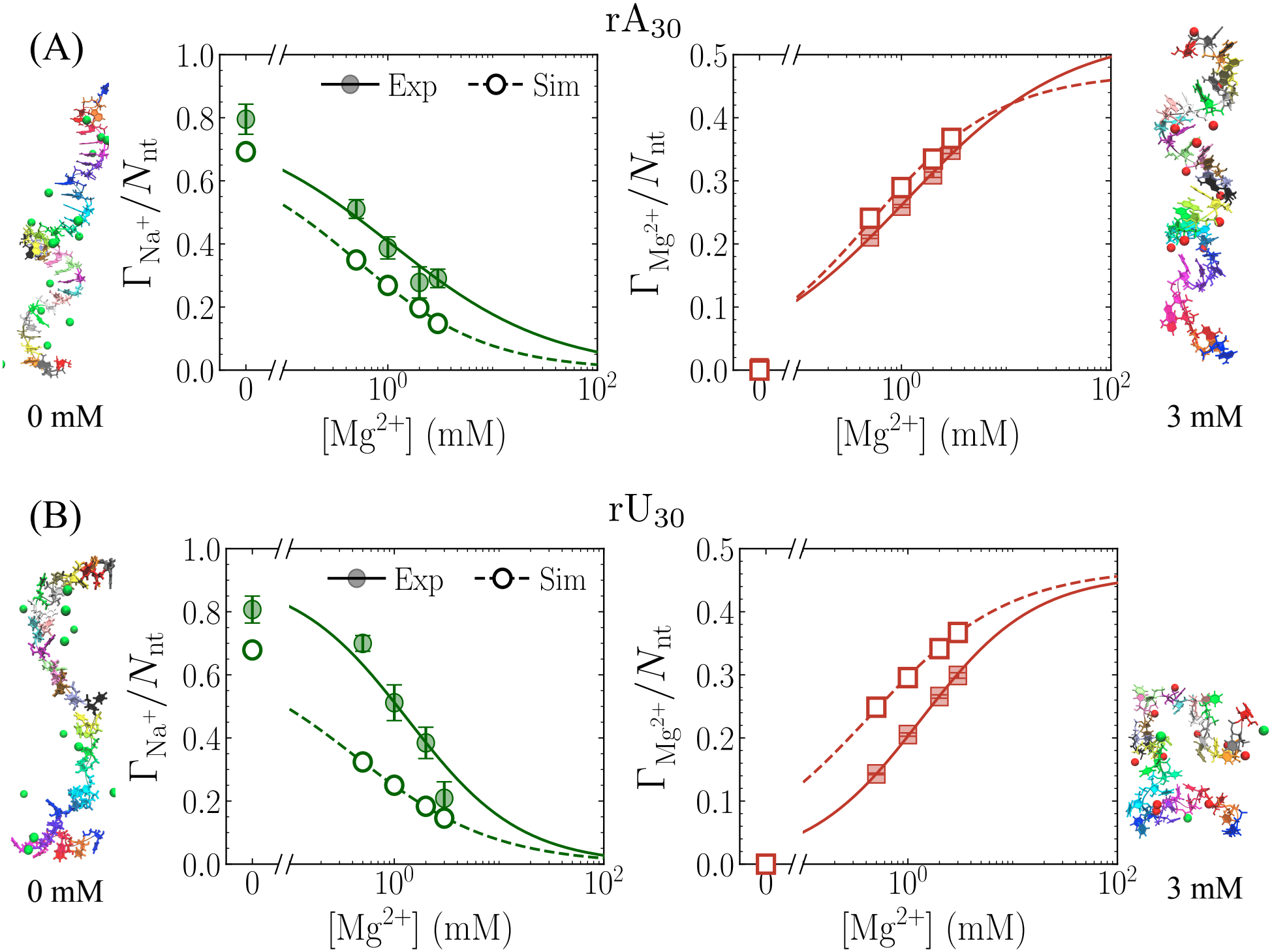
Ions around ssRNA. (A) Excess number of ions (Eq. S6 and S7), 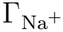 (green) and 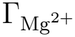 (red), per phosphate, in the vicinity of rA_30_ as a function of [Mg^2+^]. *N*_*nt*_ (=30) is the total number of nucleotides in the ssRNA constructs. Simulation results are shown as empty circles 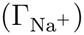 and squares 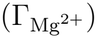. Corresponding experimental results are shown as filled markers with error bars. Lines are fits to the Hill equation. (B) Same as (A), but for the rU_30_ sequence. In all panels, [Na^+^] = 20 mM. Representative conformations are shown from CG simulations highlighting Na^+^ and Mg^2+^ ions within 1 nm from the phosphate groups.

It is noteworthy that the simulated values of Γ_*i*_ for rA_30_ and rU_30_ are nearly identical at all [Mg^2+^],^25^ despite the substantial differences in their stacking propensities. The same finding was obtained for dA_30_ and dT_30_.^42^ This implies that ion-counting measurements are largely insensitive to the sequence information. The differences between poly(rA) and poly(rU) must arise due to their distinct conformational ensembles, which is investigated next.

### Simulations and experimental SAXS profiles agree quantitatively

In Figure 3, we compare the simulated and experimental SAXS profiles,^25^ *I*(*q*), (SASBDB entries SASDFB9, SASDFF9, SASDFK9, and SASDFP9) for rA_30_ and rU_30_ at *T* = 298 K. After converting the coarse-grained conformations to all-atom structures,^43^ we computed *I*(*q*) using CRYSOL,^44^ as described previously.^42^ Both in 100 mM NaCl, and 1 mM Mg^2+^ and 20 mM NaCl, the calculated and measured profiles are in excellent agreement for both sequences over the entire range of *q* (Figures 3A–D). The residual errors between simulations and experiments, shown in the insets, are small. The Table of Contents figure shows excellent agreement between simulations and experiments at 2 mM Mg^2+^ and 20 mM NaCl.

**Figure 3:**
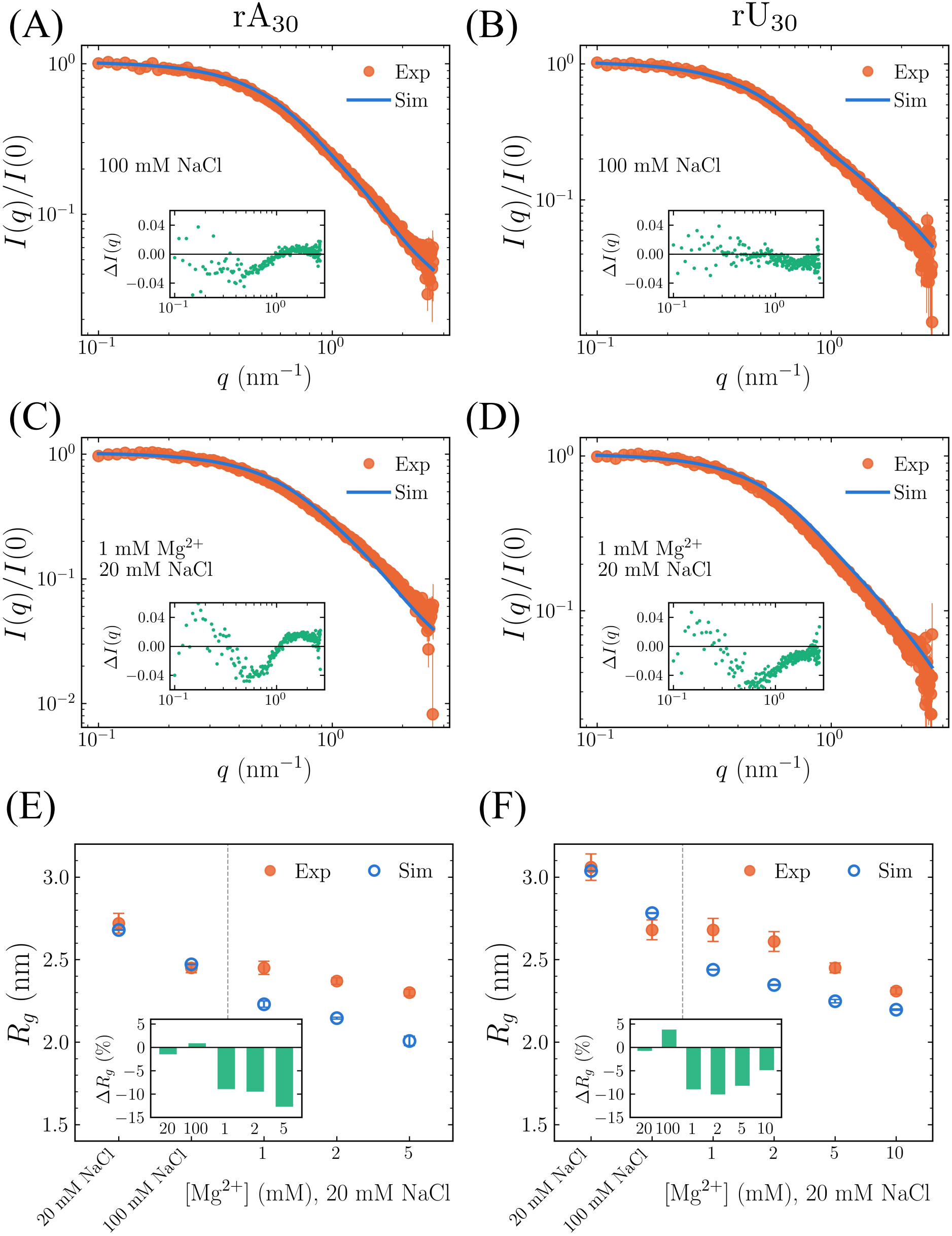
Characterizing ssRNA conformations. (A-D) SAXS profiles of rA_30_ and rU_30_ at 100 mM NaCl and at 1 mM Mg^2+^ in 20 mM NaCl. Filled orange circles represent experiment^25^ (SASBDB entries SASDFB9, SASDFF9, SASDFK9 and SASDFP9). Blue lines represent simulation. Inset plots show difference between experiment and simulation, Δ*I*(*q*) = *I*_exp_(*q*)*/I*(0) −*I*_sim_(*q*)*/I*(0). (E-F) Radius of gyration of rA_30_ and rU_30_ as a function of Mg^2+^ or NaCl. Simulation error bars are the standard error of the mean. Experimental *R*_*g*_ values and their uncertainties are taken from Ref.^25^ Inset plots show relative deviation of simulation from experiments, given as, 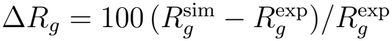.

Figures 3E and F compare the radius of gyration, *R*_*g*_, extracted from the simulations, with experiments.^25^ In monovalent salt, the calculated *R*_*g*_ values are within ≈ 4% of the measured values for both sequences. The simulations also capture the sequence dependence: in 20 mM NaCl, rU_30_ (*R*_*g*_ ≈ 3.05 nm) is considerably more expanded than rA_30_ (*R*_*g*_ ≈ 2.70 nm), in accord with experiments. Upon addition of Mg^2+^, both sequences undergo compaction, but the decrease in *R*_*g*_ is more pronounced in rU_30_ (≈ 24%) than for rA_30_ (≈ 15%) over the range of Mg^2+^ concentrations (0-10mM) examined. This might be attributed to the random coil-like conformations in rU_30_ as opposed to structured helical domains in rA_30_, due to stronger base stacking interactions. The calculated *R*_*g*_ values are within ≈ 5–12% of the experiments (insets in Figures 3E and F). The small differences may partly reflect uncertainties in the experimental *R*_*g*_ values. These are obtained from Guinier fits to the low-*q* region of the scattering profiles. The results in Figure 3 show the simulations using the TIS-RNA model accurately account for the SAXS experiments over a range of ion concentrations.

### Compaction of poly(rA) at high Mg^2+^ concentration

To characterize the polymer properties of the ssRNA chains, we fit the mean distance, *R*_*ij*_, between phosphate groups *i* and *j* to 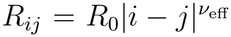, where *R*_0_ is a prefactor and *ν*_eff_ is the effective Flory exponent (see SI for details). Note that *R*_0_ depends on Mg^2+^, as shown in Fig.S3 in the SI. It is worth pointing out the proposed fit can only be used for homopolymeric sequences whose conformations are self-similar unlike heteropolymeric sequences. Because the range of |*i* − *j*| in a 30-nucleotide chain is rather limited, the values of *ν*_eff_ are only estimates of the scaling exponent.^42^ The SAXS and ion-counting experiments were performed at [Mg^2+^] ≤ 10 mM.^25^ However, short poly(rA) sequences, such as rA_20_, could undergo Mg^2+^-mediated condensation at [Mg^2+^] ≥ 30 mM.^9^ To characterize the single-chain conformations that precede condensation, we extended the simulations to 30 mM Mg^2+^.

The dependence of *ν*_eff_ on [Mg^2+^] (Figure 4A) reveals striking differences between the two sequences. (1) In the absence of Mg^2+^, *ν*_eff_ ≈ 0.76 for rU_30_ and ≈ 0.72 for rA_30_. Both values exceed the Flory value for a homopolymer in a good solvent (*ν* ≈ 0.6), which shows that in 20 mM NaCl the electrostatic repulsion between the phosphate groups is poorly screened and the chains are expanded. This is consistent with the larger *R*_*g*_ of rU_30_ in Figure 3F. (2) For both sequences, *ν*_eff_ decreases as [Mg^2+^] increases, reflecting the efficient screening of the phosphate charges by the divalent cations (Figure 2). (3) For rU_30_, *ν*_eff_ decreases modestly and saturates at ≈ 0.6 for [Mg^2+^] ≳ 10 mM. Thus, at high [Mg^2+^], rU_30_ behaves as a homopolymer in a good solvent, which is similar to our previous finding for dT_30_.^42^ (4)

**Figure 4:**
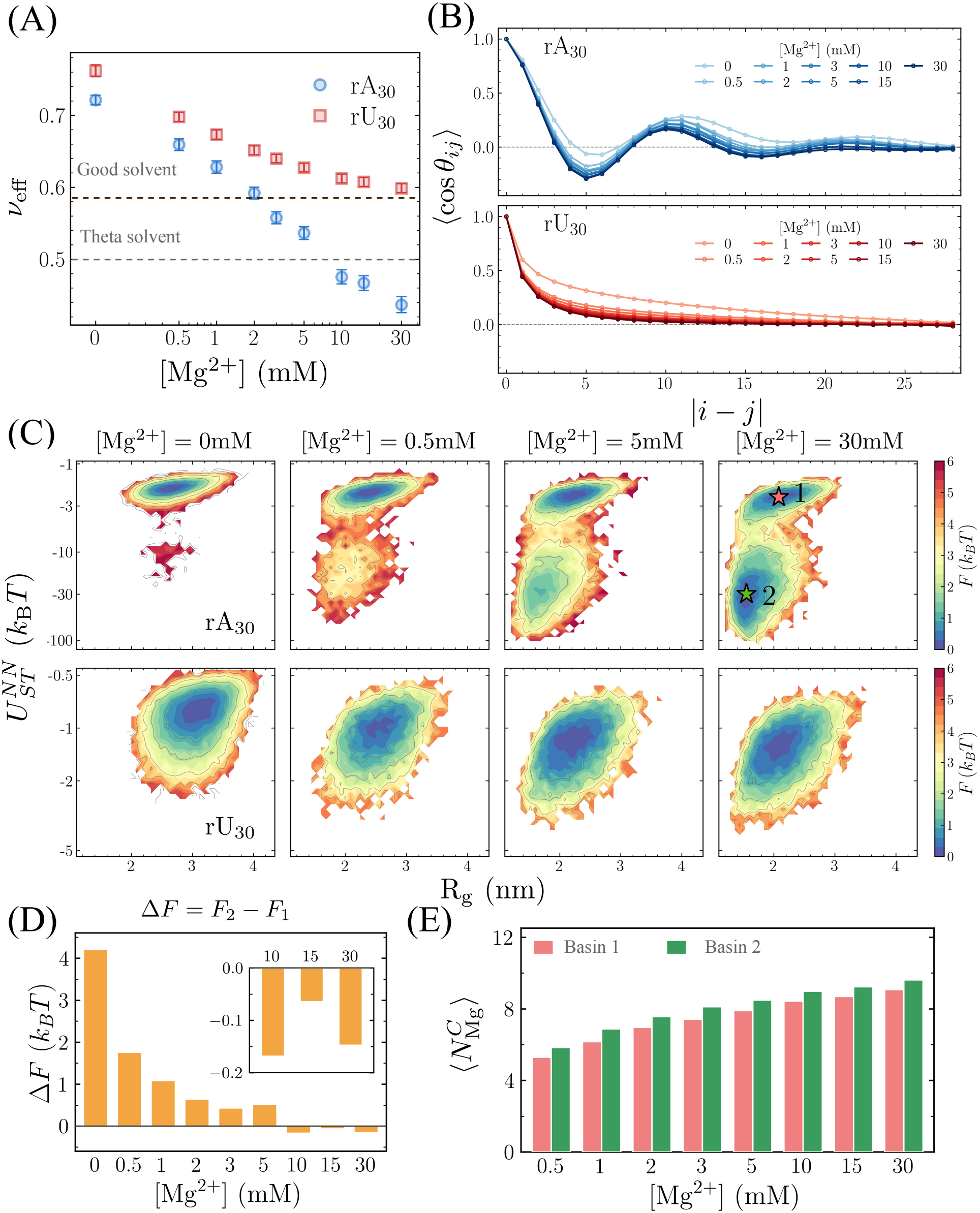
Effective Flory exponent and Free energy profiles. (A) Effective flory exponents, *ν*_*eff*_, and (B) angular correlation functions, for rA_30_ and rU_30_, as a function of Mg^2+^ concentrations. Details are in the SI. (C) Two-dimensional free energy surfaces *F*(*R*_*g*_, 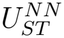) projected on *R*_*g*_ and non-neighboring stacking energy, 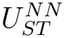, for rA_30_ (top) and rU_30_ (bottom) at 0, 0.5, 5 and 30 mM Mg^2+^ in 20 mM NaCl. In each panel the minimum of *F* is set to zero. (D) Free-energy difference, Δ*F* = *F*_basin 2_ − *F*_basin 1_, between the two basins for rA_30_ as a function of [Mg^2+^]. The basins are marked at 30 mM Mg^2+^: basin 1 (basin 2) is marked by a red (green) star. (E) Average number of Mg^2+^ ions condensed on rA_30_, 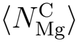, for conformations in each of the two basins. An ion is condensed if its distance from any phosphate group is within 0.15 nm of the sum of their radii.

In contrast, *ν*_eff_ for rA_30_ decreases sharply, falling below 0.5 (the value at the Θ solvent for homopolymers) at [Mg^2+^] ≳ 10 mM and reaching ≈ 0.44 at 30 mM. Therefore, Mg^2+^ drives rA_30_ into compact conformations, which are characteristic of a polymer in a poor solvent.

### Helical order in poly(rA)

To determine how [Mg^2+^] affects the local backbone geometry, we calculated the tangent correlation function, ⟨cos *θ*_*ij*_⟩, where *θ*_*ij*_ is the angle between bond vectors *i* and *j* along the sugar–phosphate backbone (Figure 4B and SI for details). In rA_30_, ⟨cos *θ*_*ij*_⟩ oscillates with a period of ≈ 11 nucleotides, which is close to the number of nucleotides per turn in an A-form helix. Thus, rA_30_ contains persistent helical segments, as was surmised previously.^18^ Remarkably, the period of the oscillations is unchanged at all [Mg^2+^] whereas the amplitude changes only modestly. In contrast, ⟨cos *θ*_*ij*_⟩ decays monotonically without oscillations in rU_30_, which is expected for a flexible random coil. In rU_30_, the decay occurs over longer values of |*i* − *j*| in the absence of Mg^2+^, reflecting the electrostatic stiffening of the backbone. However, upon addition of even modest amount (0.5 mM) of Mg^2+^ the decay of ⟨cos *θ*_*ij*_⟩ occurs over shorter |*i* − *j*| values.

The insensitivity of the local helical order in rA_30_ to Mg^2+^ is surprising, given that *ν*_eff_ decreases from ≈ 0.72 to ≈ 0.44 (Figure 4A). It follows that the Mg^2+^-induced compaction of rA_30_ does not disrupt its local helical order. This raises a natural question: what interactions compact rA_30_ without loss of helical order? To answer this, we examine the conformational features of rA_30_, including any folded structures that emerge at high [Mg^2+^].

### Coexistence between extended and compact states in poly(rA)

In Figure 4C, we constructed the two-dimensional free energy surfaces, *F*(*R*_*g*_, 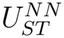), projected onto the radius of gyration (*R*_*g*_) and the non-neighboring stacking energy 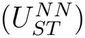. In the absence of Mg^2+^, rA_30_ populates a single basin centered at *R*_*g*_ ≈ 2.7 nm and 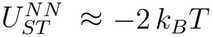 . Conformations with substantially larger stacking energies are rarely sampled, due to electrostatic repulsion between the poorly screened phosphate groups that prevent the non-neighboring bases from approaching each other. Upon addition of 0.5 mM Mg^2+^, a broad, shallow region of compact conformations (*R*_*g*_ ≈ 1.6–2.5 nm) with 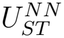ranging from ≈ −5 to −40 *k*_*B*_*T* becomes accessible. At 5 mM, this region develops into a distinct second basin at *R*_*g*_ ≈ 1.7 nm and 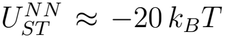 . At 30 mM, the compact state becomes the global minimum (*R*_*g*_ ≈ 1.5 nm, 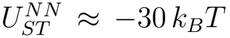), although the extended state remains populated. Thus, Mg^2+^ shifts the equilibrium between the two distinct states of rA_30_: an extended ensemble consisting of helical domains (basin 1) and a compact state stabilized by extensive non-neighboring stacking (basin 2). The free energy difference between them, Δ*F*(= *F*_2_ − *F*_1_), as a function of [Mg^2+^] shows (Figure 4D) that above [Mg^2+^]=10, 15, and 30 mM, the compact state (basin 2) becomes modestly more favorable.

The free energy profiles for rU_30_ are qualitatively different, featuring a single broad basin at all Mg^2+^ concentrations. The value of 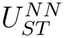 is small (≈ −1 *k*_*B*_*T*), consistent with the low propensity of uracil to form non-neighboring stacks (Figure 1E). As [Mg^2+^] increases, the basin shifts from *R*_*g*_ ≈ 3.0 nm to ≈ 2.1 nm, with only a slight increase in stacking. Hence, the compaction of rU_30_ is driven by the screening of electrostatic repulsion and not by the formation of specific stacked structures. This accounts for the behavior of rU_30_ as a random coil in a good solvent at high [Mg^2+^] (Figure 4A).

Figure 5 shows the representative conformations from each basin at [Mg^2+^] = 30 mM. In basin 1, rA_30_ is extended and consists of several short helical domains connected by flexible unstacked regions (Figure 5A). In contrast, the basin 2 populates compact conformations (Figure 5B). In the representative conformation (see Figure 5B), two helical segments fold back and stack against each other through a series of non-neighboring stacks. The arc diagram shows that these contacts connect nucleotides from the two segments in an antiparallel, hairpin-like arrangement.

**Figure 5:**
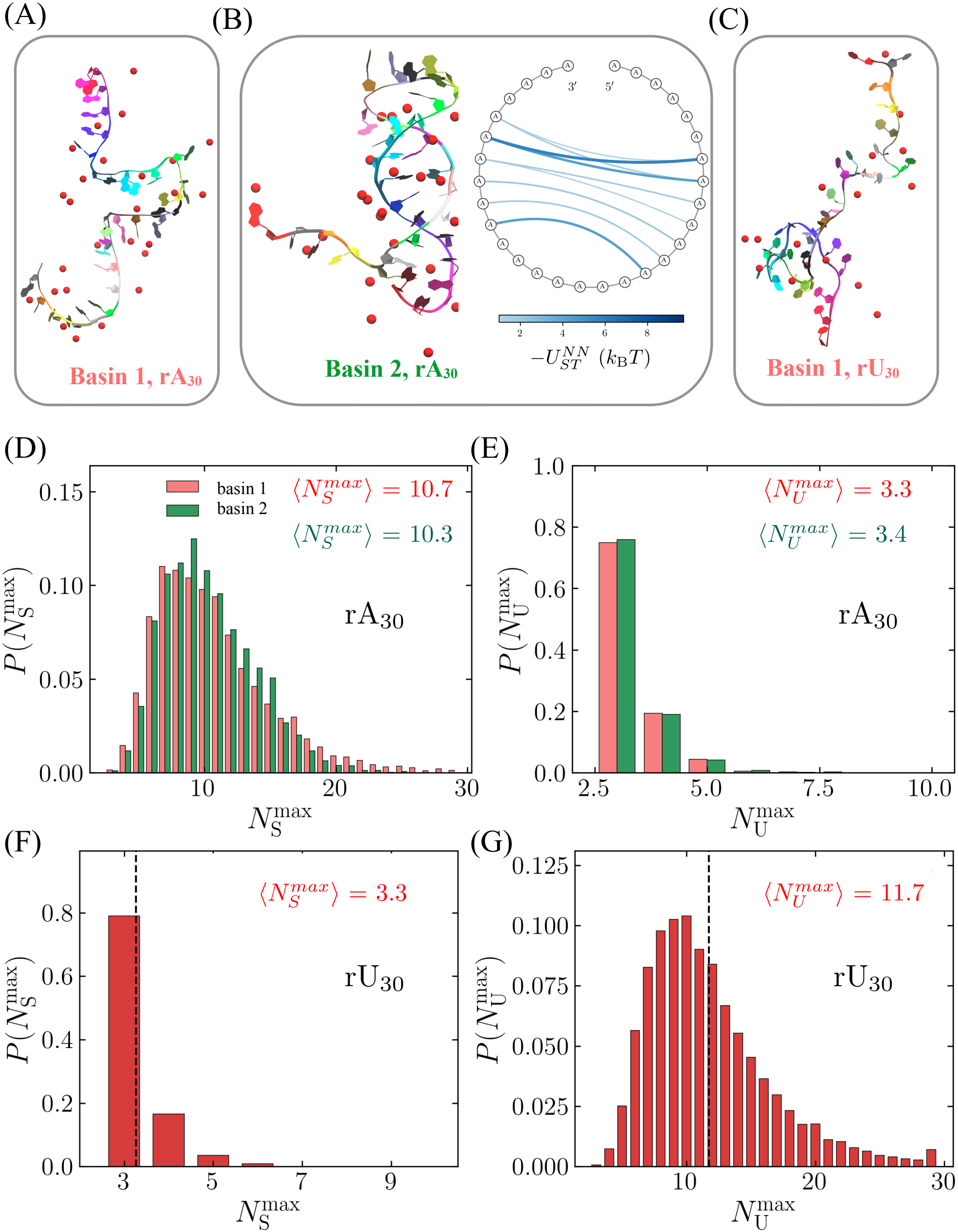
Structural fingerprints of the conformations belonging to the two basins. Representative conformations generated using simulations using the TIS-RNA model for rA_30_ and rU_30_ at 30 mM Mg^2+^ in 20 mM NaCl. (A) Extended conformation of rA_30_ from basin 1 (red star in Figure 4C), consisting of short helical segments. (B) Compact conformation of rA_30_ from basin 2 (green star in Figure 4C), stabilized by non-neighboring base stacking. The arc diagram below shows the non-neighboring stacking contacts in this conformation. A pair of nucleotides *i* and *j* (|*i* − *j*| ≥ 2) is connected by an arc if 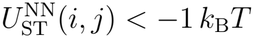 . (C) Representative conformation of rU_30_ from the single free energy basin (Figure 4C), which resembles a random coil with few stacked bases. In all the panels, nucleotides are shown in different colors, and Mg^2+^ ions within 1 nm of the RNA are shown as red spheres. Distributions of the longest contiguous stacked (D) 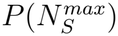and unstacked stretches (E) 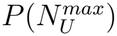 of rA_30_ at 30 mM Mg^2+^. Distributions are plotted separately for conformations belonging to basin 1 (red) and basin 2 (green). (F, G) Same as (D, E), except the results are for rU_30_. See SI for details of persistent stack calculation.

The structural order may be assessed using the length of the longest contiguous stretch of stacked, 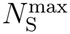, and unstacked nucleotides, 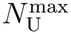 (see SI). For rA_30_, the distributions of 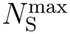in the two basins are nearly identical, with 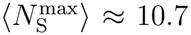 in basin 1 and ≈ 10.3 in basin 2 (Figure 5D). This length is close to the number of nucleotides per turn of an A-form helix, and to the period of the oscillations in ⟨cos *θ*_*ij*_⟩ (Figure 4B). The unstacked stretches are short, 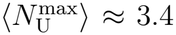, in both basins (Figure 5E). Thus, the transition from basin 1 to basin 2 does not disrupt the backbone helicity. The compact state of rA_30_ is assembled from intact, approximately one-turn helices held together by non-neighboring stacks. This explains why local helical order persists despite global collapse in basin 2. rU_30_ shows the opposite trend, where the stacked stretches are short 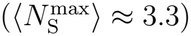, and unstacked stretches are long 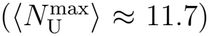, (Figures 5F and G). This is consistent with the random coil like conformations of rU_30_ (Figure 5C), where short stretches of stacked bases are connected by longer stretches of unstacked bases.

### Role of Mg^2+^ binding

To determine whether Mg^2+^ plays a role in stabilizing rA_30_ conformations beyond charge screening, we calculated the number of condensed Mg^2+^ ions, 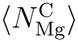, in each basin. An ion is considered condensed if it is within 0.15 nm of the sum of the Mg^2+^ and phosphate radii. As [Mg^2+^] increases 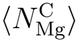 increases in both the basins, consistent with ion-counting experiments. The mean number of condensed Mg^2+^ ions is only modestly higher in basin 2 than in basin 1 (Figure 4E), leaving open whether specific Mg^2+^ interactions help stabilize the compact basin. Consequently, the P–Mg^2+^ radial distribution function, *g*(*r*), shows that Mg^2+^ binds predominantly through direct contact with the phosphates (see Figure S1). This binding mode is the same in basins 1 and 2 (Figure S2).

### Importance of Non-Neighboring Stacks in poly(rA) length

To assess the relevance of non-neighboring stacks, we simulated rA_30_ and rA_120_ in the absence and presence 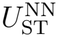 at [Mg^2+^] = 0 and 30 mM. The monovalent ion concentration was fixed at 20 mM NaCl. The results in Figures 6A and B lead to the following conclusions. (1)

**Figure 6:**
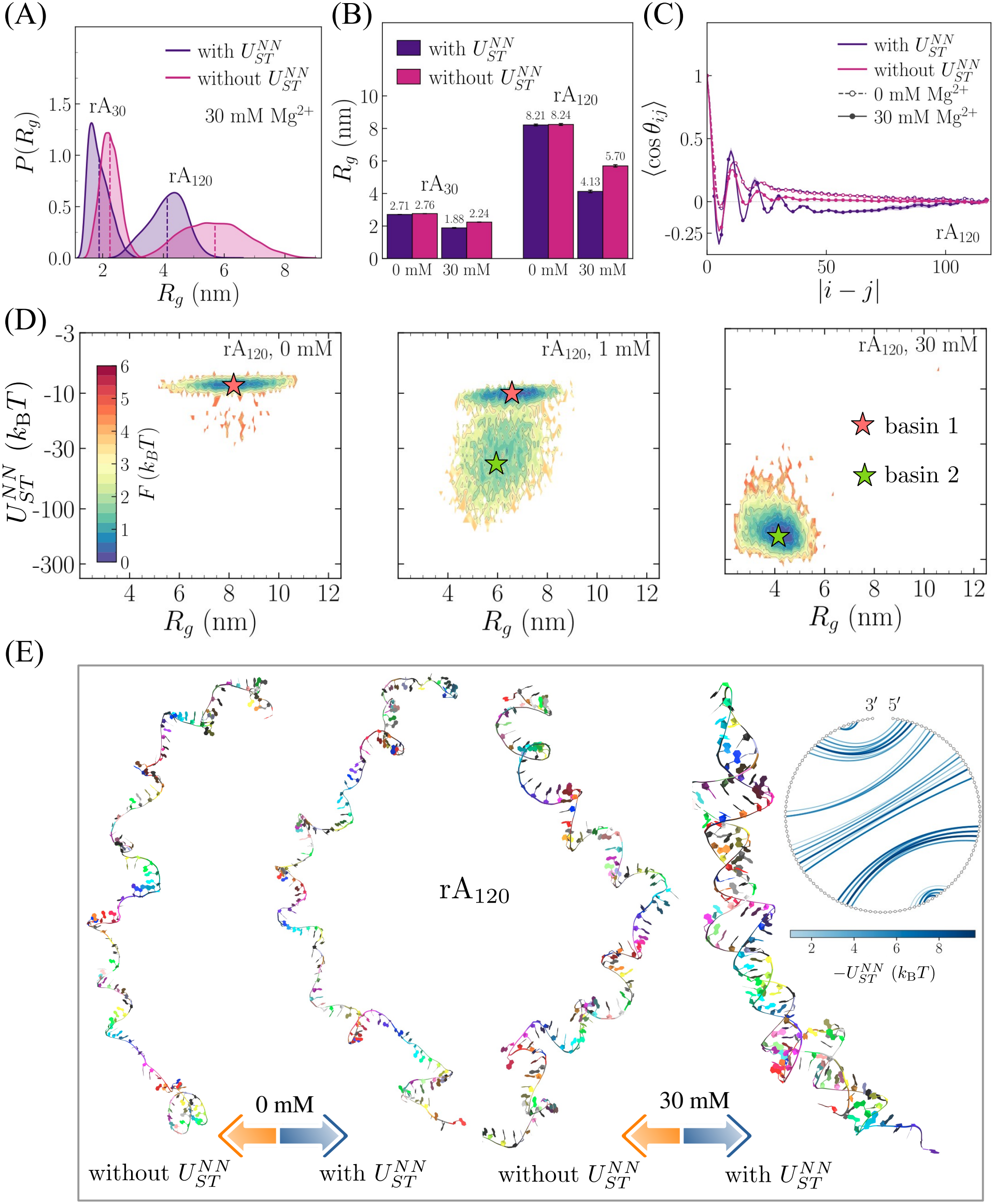
Importance of Non-neighboring stacking in poly(rA). (A) Distributions of the radius of gyration (*R*_*g*_) for rA_30_ and rA_120_ with and without non-neighboring stacking potential, 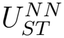 . (B) Average *R*_*g*_ for rA_30_ and rA_120_. (C) Tangent correlation function, ⟨cos *θ*_*ij*_ ⟩, as a function of |*i* − *j*| for rA_120_. (D) Two-dimensional free energy surfaces *F*(*R*_*g*_, 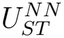) projected on *R*_*g*_ and 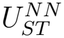, for rA_120_. In each panel the minimum of *F* is set to zero. (E) Representative conformations of rA_120_ (with and without 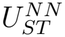).

In the absence of Mg^2+^ we find that 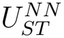 is not relevant. (2) Both in rA_30_ and rA_120_, the average values of the radius of gyration do not change (Figures 6(B)). (3) At 30 mM Mg^2+^, rA becomes more compact, with the effect being more pronounced for the longer chain. The value of *R*_*g*_ in rA_30_ decreases by ≈ 16% (from 2.2 nm to 1.9 nm) upon inclusion of 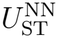. Interestingly, the decrease is more pronounced in rA_120_, ≈ 27% (from 5.7 nm to 4.1 nm). Although only two lengths were investigated, the results suggest that charge screening by Mg^2+^ enables distant bases to approach one another, thereby facilitating non-neighboring base stacking. Trends in the tangent correlation functions (Figure 6C) reinforce these conclusions. At 0 mM, ⟨cos *θ*_*ij*_⟩ with and without 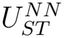 are indistinguishable. At this length, helical order is determined by nearest-neighbor stacking. At 30 mM, the effect is more striking in rA_120_. With 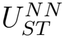, the oscillations are stronger and persist up to |*i* − *j*| ≈ 30.

In addition, ⟨cos *θ*_*ij*_⟩ is negative over a broad range, 40 ≲ |*i* − *j*| ≲ 100. Without 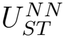 the correlation vanishes beyond |*i* − *j*| ≈ 25. Negative correlations at large separations imply that distant segments are, on average, antiparallel.

The two-dimensional free energy surfaces, *F*(*R*_*g*_, 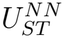), of rA_120_ (Figure 6D) capture these trends. At 0 mM, a single basin corresponding to the extended state (basin 1) is populated, with *R*_*g*_ ≈ 8 nm and 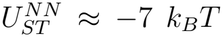 . At 1 mM, a second basin (basin 2) with 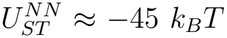 emerges. At 30 mM, only the compact basin, with *R*_*g*_ ≈ 4 nm and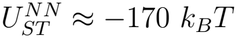, is resolved.

Representative conformations confirm this picture (Figure 6E). At 0 mM, rA_120_ is extended with and without 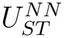 . At 30 mM, the chain without 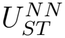 remains extended, whereas with 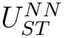 the helical segments fold back and pack against one another to form hairpin-like structures. The arc diagram shows that the non-neighboring stacks pair distant segments in an antiparallel manner, which accounts for the negative tangent correlations at large |*i*−*j*|. The same architecture is found in basin 2 of rA_30_ (Figure 5B). Hence, both Mg^2+^ concentration and chain length act in concert to drive the collapse of poly(rA), resulting in the formation of ordered structures.

## Conclusions

We have used the TIS-RNA model that includes non-neighboring stacking interactions (calculated by analyzing over 2,600 PDB structures) to simulate the conformational changes in polyA and polyU as a function of Mg^2+^ concentration. The simulations are validated by comparison with two distinct experiments. Apart from the A–A stacking strength, which was calibrated to reproduce the helical order of rA_30_, no parameter in the TIS-RNA force field was adjusted to fit the ion-counting or SAXS data. (1) We show that the excess ions around the ssRNAs as a function of Mg^2+^ at a fixed [Na^+^] are in very good agreement with ion counting experiments.^5^ As a byproduct, we find that rA_30_ is helical at all Mg^2+^ concentrations (including zero) whereas rU_30_ adopts random coil-like structures. (2) The simulations quantitatively reproduce the experimental^5^ SAXS profiles. The differences between the calculated and measured structure factor is at most ∼ 5% at all wave vectors.

We also make predictions that could be tested in experiments. (i) The conformations of rA_30_ are helical at all Mg^2+^ concentrations. In contrast, rU_30_ is disordered. Both sequences contain the same number of phosphate groups, and we attribute their different conformations to stronger neighboring and non-neighboring stacking interactions in rA_30_. (ii) In contrast to rU_30_, we predict that rA_30_ should be compact at sufficiently high Mg^2+^ concentrations. This prediction could be tested using single-molecule Förster resonance energy transfer (smFRET) or optical tweezer experiments. The latter would require attaching handles to the ends of the chains because of their sizes. (iii) The prediction that the conformations of polyA_*n*_ should depend on length (*n*) raises the tantalizing possibility it could undergo helix to a state with multiple helices (helix bundles) transition for large *n* could be tested. Such a transition was shown in homopymeric protein-like sequences.^45^

Finally, we take the liberty to speculate about phase separation in polyA. The simulations show that the impact of 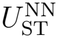 increases with [Mg^2+^] and chain length. Interestingly, experiments show that these two variables enhance the phase separation propensity of polyA.^9^ The non-neighboring stacks that compact a single chain could also mediate inter-chain contacts in the dense phase. This provides a plausible explanation for the observation that Mg^2+^-induced condensation of polyA is kinetically arrested.^9^ For example, our simulations show that, at [Mg^2+^] ≥ 0.5 mM, rA_30_ populates a compact conformation stabilized by multiple non-neighboring stacks. At [Mg^2+^] = 30 mM, the favorable non-neighboring stacking energy of such a conformation is substantial (Figure 4C). If similar non-neighboring stacks form between chains in the dense phase, they would be both energetically and entropically favorable. The entropic contribution would arise from the multiplicity of possible stacking partners from many chains.^46,47^ The resulting inter-chain networks in the condensates would be long lived, accounting for the observed kinetic arrest.

## Acknowledgments

We are grateful to Lois Pollack and Serdal Kirmizialtin for useful discussion and correspondence. This work was supported by a grant from the NSF (CHE 2320256) and the Welch Foundation through the Collie-Welch Chair (F-0019). We acknowledge the Texas Advanced Computing Center (TACC) (Frontera Pathways allocation MCB23073), and the Pittsburgh Supercomputing Center (PSC), the National Center for Supercomputing Applications (NCSA), and the Rosen Center for Advanced Computing at Purdue University for providing generous computational resources (ACCESS allocation BIO240220).

## TOC Graphic

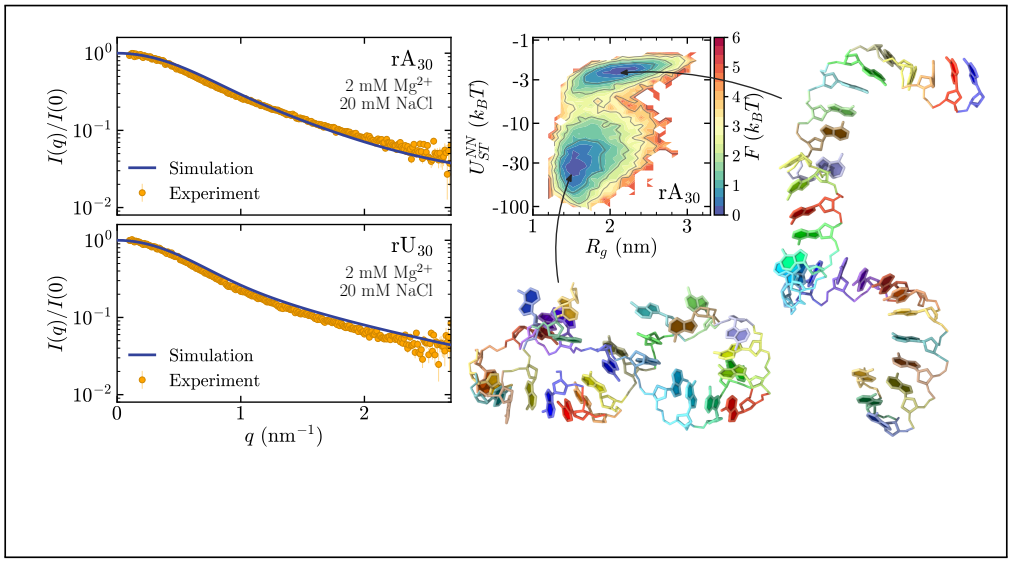

## Notes

### Competing Interest Statement

The authors have declared no competing interest.

