## Supplementary Figures S1-S4 and Tables S1-S2 for "Length and Mg^2+^ dependent conformational changes in homopolymeric single-stranded RNA sequences"

### Supporting Information for “Length and $Mg^{2+}$ dependent conformational changes in homopolymeric single-stranded RNA sequences”


Balaka Mondal[1], Farkhad Maksudov[1], D. Thirumalai[1,2*]

*[1]Department of Chemistry, The University of Texas, Austin, TX 78712, USA; [2] Department of Physics, The University of Texas, Austin, TX 78712, USA*

E-mail: dave.thirumalai@gmail.com

### Computational Details:

**Simulations:** We used OpenMM[1] toolkit for to simulate the polyA and polyU sequences. The simulations were performed on a Graphics Processing Unit (GPU). To account for the long-range nature of the Coulomb interactions we used Particle-Mesh-Ewald (PME) algorithm.[2] We integrated the Langevin equation in the low friction limit.[3] The equation of motion for a site with coordinate $\vec{r_i}$, is,

$$m_i\ddot{\vec{r_i}} = -m_i\zeta\dot{\vec{r_i}} + \vec{F_c} + \vec{\Gamma}, \tag{S1}$$

where $m_i$ is the mass of the bead, $\zeta$ is the friction coefficient, $\vec{F_c} = -\frac{\partial U_{TIS-ION}(\{\mathbf{r}\})}{\partial \vec{r_i}}$ is the systematic force, and $\vec{\Gamma}$ is the random force with a white noise spectrum. The autocorrelation function of the random force in the discretized form is $\langle\Gamma(t)\ \Gamma(t+nh)\rangle = \frac{2\zeta m_i k_B T}{h}\delta_{0,n}$, where $n = 0, 1, ...$ and $\delta_{0,n}$ is the Kronecker delta function. The equations of motion were integrated using the Langevin leap-frog method[4] using $\zeta = 0.01$ ps$^{-1}$. We used an integration time step of 5 femtoseconds (fs) to advance the simulations. Time is measured in the unit of $\tau$. In real time it is given by, $\tau = (\text{time step}) \times (\text{data output frequency}) = 2\,\text{fs} \times 5000 = 10\,\text{ps}.$. All the simulations were carried out at $T = 298$ K.

**Radius of gyration, $R_g$:** The radius of gyration, $R_g$ is calculated using,

$$R_g = \sqrt{\frac{1}{2{N_S}^2}\sum_{i=1}^{N_S}\sum_{j=1}^{N_S} r_{ij}^2}, \tag{S2}$$

where $N_S$ is the total number of coarse-grained sites in the ssRNA chain, and $r_{ij}$ is the distance between beads $i$ and $j$.

**Effective Flory exponent, $\nu_{eff}$:** To obtain $\nu_{eff}$, we fit the calculated mean distance $R_{ij}$ between the phosphate groups $i$ and $j$ using,

$$R_{ij} = R_0|i-j|^{\nu}, \tag{S3}$$

where $R_0$ cation dependent is the prefactor. The equation above should only be used for homopolymers. For heteropolymers, the assumption that the ssRNA polymers are self-similar at all scales (two segments with identical $|i-j|$ values would have the same statistical properties) is violated. Due to the finite value of $N_S$ the range of $|i-j|$ is limited which likely effects that the extracted values of $\nu_{eff}$ and $R_0$.

**Persistent stacks:** To describe the effects of stacking in ssRNA, we calculated $p_S$, is related to the helix content.[5] We assume that each nucleotide is either in a stacked ($S$) or in a random coil state ($C$). To measure the stacking propensity of the $i^{th}$ nucleotide, we calculated the sugar-phosphate dihedral angles, $\psi(P_i, S_i, P_{i+1}, S_{i+1})$ and $\phi(S_i, P_{i+1}, S_{i+1}, P_{i+2})$, and compared them to $\psi_B$ and $\phi_B$ values in an ideal A-form helix. If the deviations $\delta\psi(= |\psi - \psi_B|)$ and $\delta\phi(= |\phi - \phi_B|)$ are within 15% of the ideal helix parameters, we consider the nucleotide to be in the $S$ state. We define $p_S$ for a given ssRNA conformation as,

$$p_S = \frac{\sum_{n}^{n_S} N_{st}\Theta(N_{st} - 3)}{N_S^I}, \tag{S4}$$

where $n_S$ is the number of consecutive stacks along the ssRNA contour, $N_{st}$ is the length of the $n^{th}$ stack and $N_S^I$ is the length of the persistent stacks in completely stacked ideal B helix, and $\Theta(N_n - 3)$ is unity only if $N_n \geq 3$. A minimum of three consecutive nucleotides ($N_{st} \geq 3$) should be in the state $S$ to obtain a meaningful value for $p_S$.

**Angular correlation function, $C(n)$:** The orientational order along the contour of the chain is using,

$$C(n) = \frac{1}{N_n} \sum_{\substack{i,j \\ |j-i|=n}} \langle \cos(\theta_{i,j}) \rangle, \tag{S5}$$

where $n = |j - i|$ is the contour separation, $N_n$ is the number of pairs with $|j - i| = n$ and $\theta_{i,j}$ is the angle between $i^{th}$ and $j^{th}$ bond vectors. The symbol $\langle \rangle$ an average over the is ensemble of conformations in the simulations. In calculating $C(n)$, we used sugar-phosphate bond vectors along the backbone.

**Excess ions, $\Gamma_i$, in simulations:** Ion-counting experiments measure $\Gamma_i$, which in simulations is calculated using the Kirkwood–Buff integral,[6,7]

$$\Gamma_i = \int_V \left[ C_i(r) - C_i^B \right] dV = C_i^B \int_V \left[ g_i(r) - 1 \right] dV, \tag{S6}$$

where $C_i(r)$ is the local concentration of species $i$ at a distance $r$ from the RNA, $g_i(r) = C_i(r)/C_i^B$ and $V$ is the volume over which the integral is evaluated. In Eq. S6 $C_i^B$ is the bulk concentration of species $i$ evaluated at distances far from the RNA. Because ions accumulate near the polyanion, $C_i^B$ differs from the input concentration, $C_i^S = N_i/V_S$, where $N_i$ is the total number of ions of species $i$ and $V_S = L^3$ is the volume of the simulation box of length $L$.

For the flexible ssRNA sequences, we treat the ion distribution as spherically symmetric about the center of mass of the RNA. Thus, Eq. S6 becomes,

$$\Gamma_i = 4\pi C_i^B \int_0^{r_c} \left[ g_i(r) - 1 \right] r^2 \, dr, \tag{S7}$$

where $r$ is the distance of an ion of species $i$ from the center of mass of the RNA, and $r_c = L/2$. In practice, the integral converges well within $r_c$ because the deviations of $C_i(r)$ from $C_i^B$ are localized near the RNA. The values of $\Gamma_i$ were obtained by averaging over the conformations sampled at equilibrium in the CG simulations.

**Radial distribution functions indicate direct $P$-Mg binding:** The P–$Mg^{2+}$ radial distribution function, $g(r)$, has a sharp peak at $r \approx 0.29$ nm, corresponding to direct contact, and a weaker peak at $r \approx 0.8$ nm (Figure S1). The second peak vanishes when directly bound ions are excluded. It therefore arises from ions bound to neighboring phosphates ($P_{i\pm1}$, $P_{i\pm2}$). Thus, in the TIS-RNA model, $Mg^{2+}$ binds the RNA almost exclusively through direct contact. The $g(r)$ profiles of $rA_{30}$ and $rU_{30}$ are nearly identical, consistent with their similar $\Gamma_{Mg^{2+}}$ values. Figure S2 shows that both in basin 1 and basin 2 of $rA_{30}$ at 30 mM $Mg^{2+}$, the primary mode of $P$-$Mg^{2+}$ interaction is through direct binding.

Table S1: Parameters for the non-neighboring A–A stacking interaction used in the TIS-RNA simulations at $T = 298$ K. The non-neighboring stacking potential, $U_{ST}^{NN} = U_{ST}^{0}/(1 + u_1^{\mathrm{NN}})$. The spring constants, which are identical for A–A and U–U $U_{ST}^{NN}$ interactions, are $k_{BB} = k_{BS} = k_{SS} = 5.00$ ( $\text{Å}^{-2}$), $k_\theta = 15.0$ ($\text{rad}^{-2}$), and $k_\psi = 7.0$. The reference geometric parameters were determined from the dominant peaks in the PDB-derived A–A non-neighboring stacking distributions.

| Parameter | Value |
| --- | --- |
| $U_{ST}^{0}$ | $-5.74$ (kcal $\text{mol}^{-1}$) |
| $d_{BB}^{0}$ | 3.69 (Å) |
| $d_{BS}^{0} = d_{SB}^{0}$ | 6.74 (Å) |
| $d_{SS}^{0}$ | 10.9 (Å) |
| $\theta_{1,0} = \theta_{2,0}$ | 1.80 (rad) |
| $\psi_{\text{syn}}$ | 0.582265 (rad) |
| $\psi_{\text{anti}}$ | 2.683236 (rad) |

Table S2: Parameters for the non-neighboring U–U non-neighboring stacking ($U_{ST}^{NN}$) interaction at $T = 298$ K. The $U_{ST}^{NN}$ potential has the same functional form and force constants as the A–A interaction (Table S1).

| Parameter | Value |
| --- | --- |
| $U_{ST}^{0}$ | $-3.33$ (kcal $\text{mol}^{-1}$) |
| $d_{BB}^{0}$ | 4.02 (Å) |
| $d_{BS}^{0} = d_{SB}^{0}$ | 6.50 (Å) |
| $d_{SS}^{0}$ | 8.70 (Å) |
| $\theta_{1,0} = \theta_{2,0}$ | 1.80 (rad) |
| $\psi_{\text{syn}}$ | 0.582265 (rad) |
| $\psi_{\text{anti}}$ | 2.683236 (rad) |

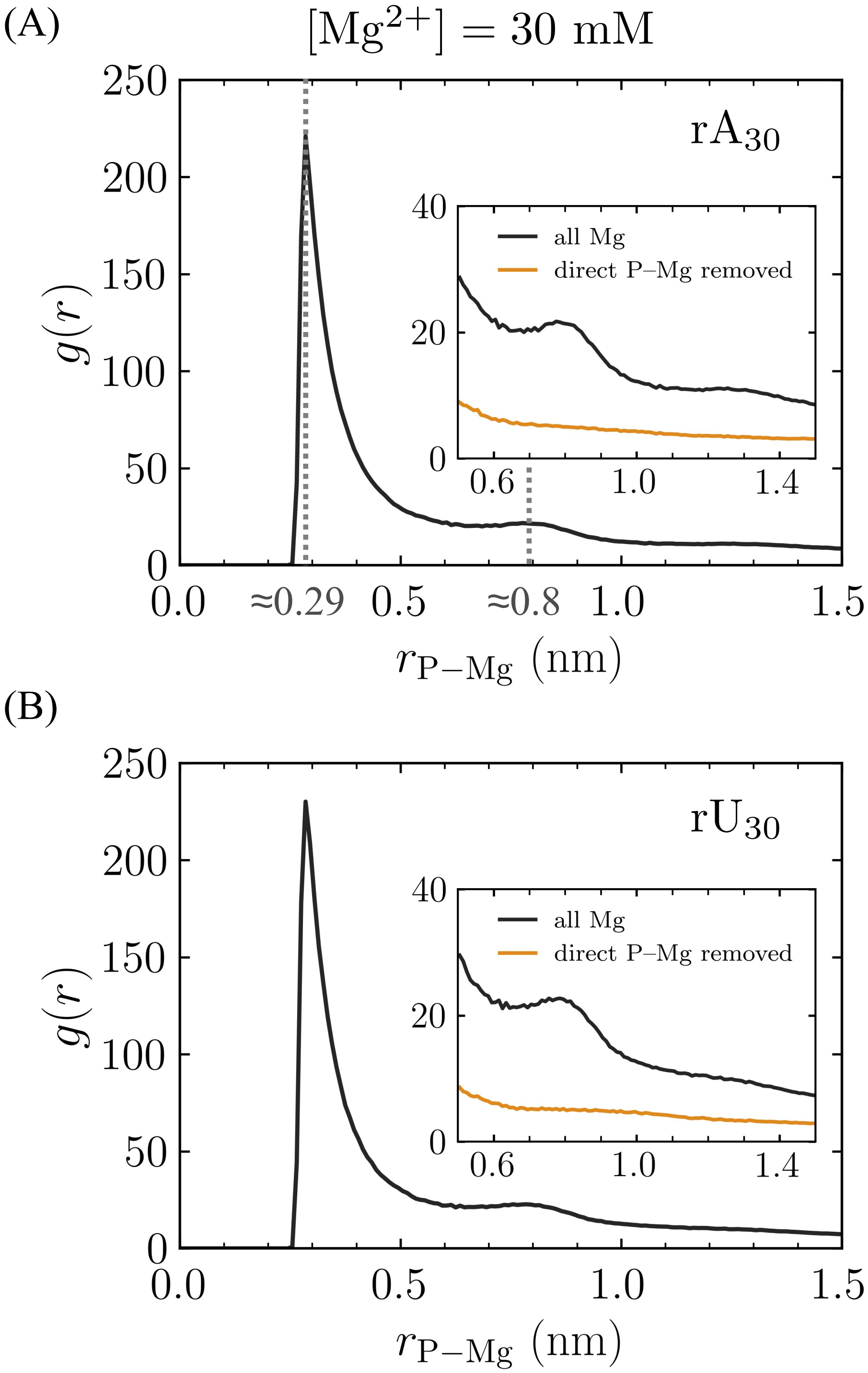


Figure S1: (A) Radial distribution function, $g(r)$, between phosphate (P) beads and $Mg^{2+}$ ions for $rA_{30}$ at 30 mM $Mg^{2+}$ in 20 mM NaCl. The inset compares the full $g(r)$ with $g(r)$ computed after excluding all $Mg^{2+}$ ions in direct contact with a phosphate (orange). An ion is considered in direct contact if it lies within 0.44 nm ($r_P + r_{Mg} + 0.15$ nm) of any P bead. The second peak disappears when directly bound ions are excluded. This shows that the second peak arises from $Mg^{2+}$ ions bound to neighboring phosphates ($P_{i\pm1}$, $P_{i\pm2}$). (B) Same as (A), except the results are shown for $rU_{30}$.

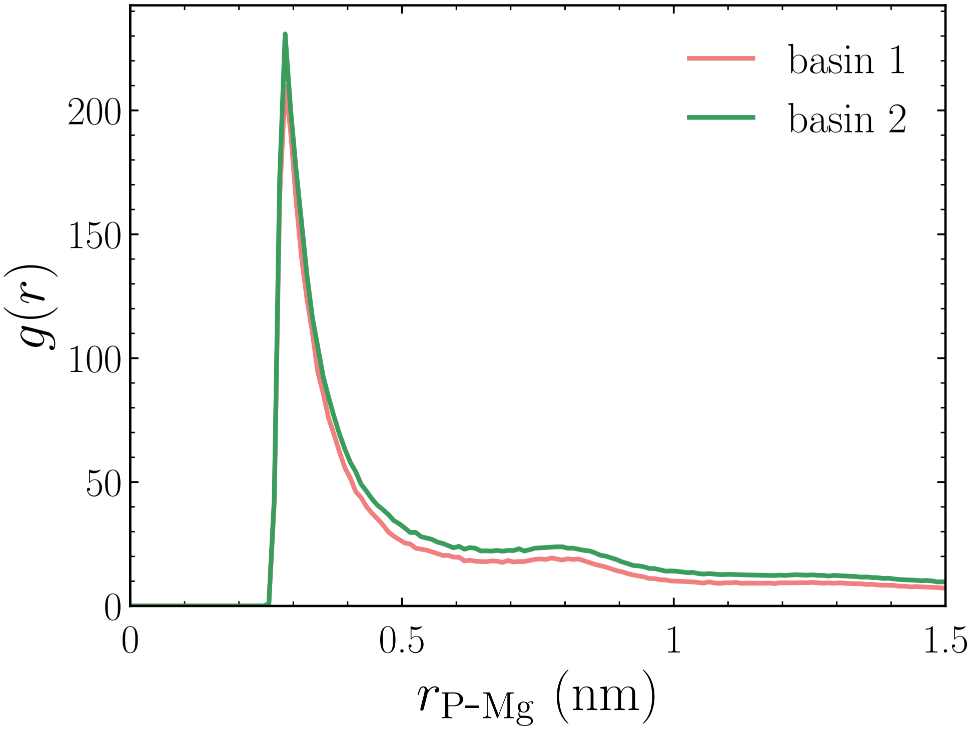



Figure S2: $g(r)$ between phosphate (P) beads and $Mg^{2+}$ ions corresponding to basin 1 (red) and basin 2 (green) conformations of $rA_{30}$ at 30 mM $Mg^{2+}$ in 20 mM NaCl.

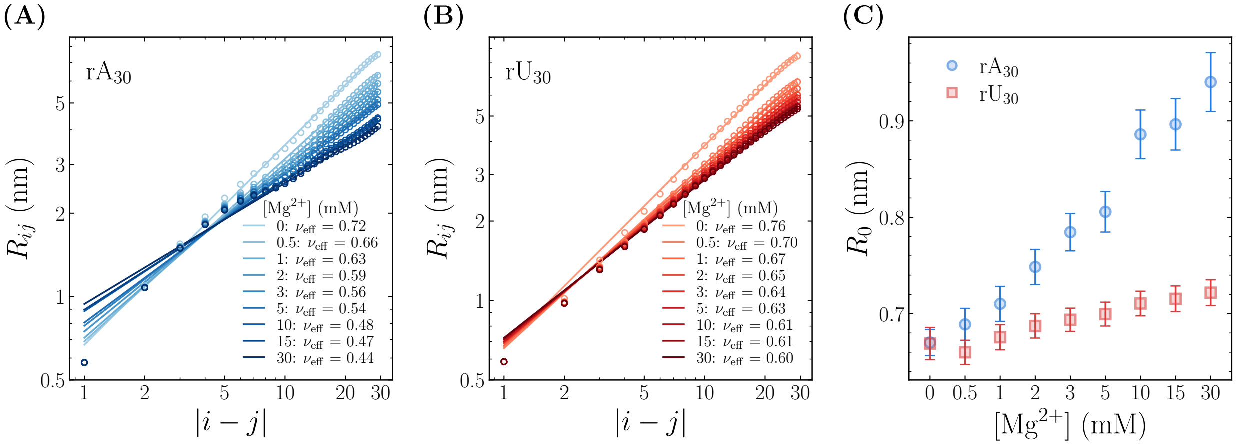



Figure S3: Effective Flory scaling of $rA_{30}$ and $rU_{30}$ as a function of $Mg^{2+}$ concentration. (A, B) Mean distance $R_{ij} = \langle|\mathbf{r}_i - \mathbf{r}_j|\rangle$ between the phosphate beads of nucleotides $i$ and $j$ as a function of their separation along the chain, $|i-j|$. Symbols represent simulation data, while lines are fits to $R_{ij} = R_0|i-j|^{\nu_{\text{eff}}}$. (C) Fitted prefactor $R_0$ as a function of $[Mg^{2+}]$ for $rA_{30}$ (circles) and $rU_{30}$ (squares).

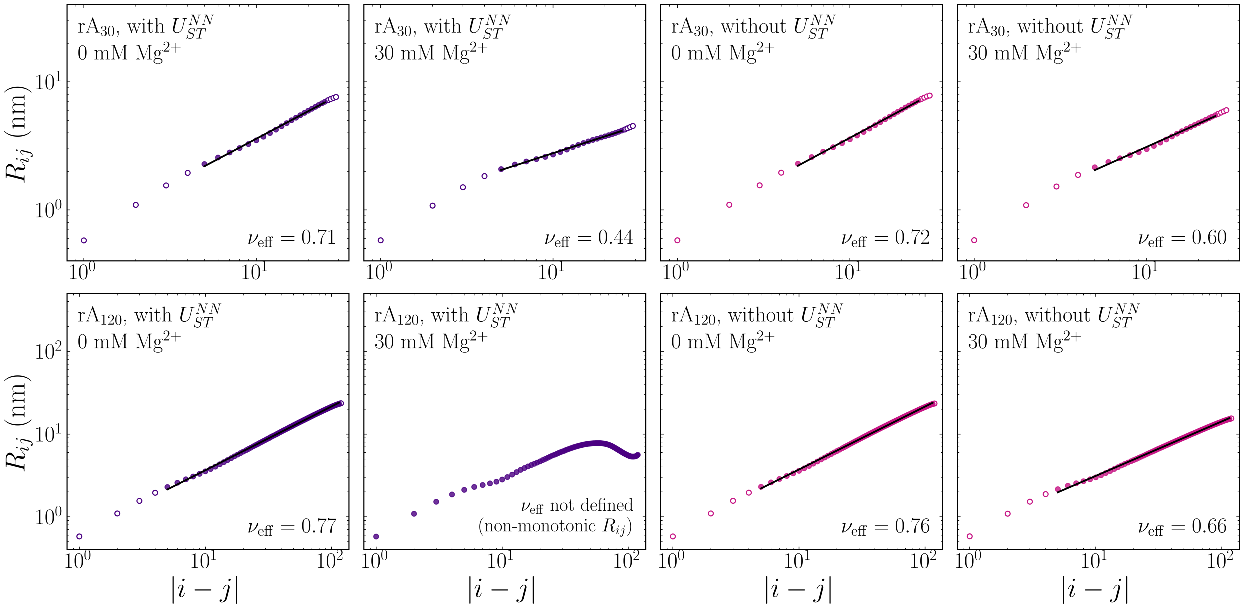


Figure S4: Effective Flory scaling of rA$_{30}$ and rA$_{120}$ at [Mg$^{2+}$] = 0 mM and 30 mM with and without non-neighboring stacks ($U_{ST}^{NN}$).
